# Distinct Neural Dynamics in Emotional Memory Encoding Between Insomnia and Healthy Sleepers

**DOI:** 10.64898/2026.11.30.770388

**Authors:** Sen Mu, Shengzi Zeng, Danni Chen, Shirley X. Li, Xiaoqing Hu

## Abstract

**Study Objectives:** This study aims to examine whether insomnia is associated with altered electrophysiological neural activities during encoding of negative memory and whether time-resolved scalp EEG patterns can differentiate between insomnia and healthy participants.

**Methods:** Individuals with primary insomnia disorder (ID; N = 34) and healthy controls (HC; N = 35) encoded cue-target pairs consisting of neutral pseudoword cues and negative or neutral pictures. We examined memory encoding using event-related potentials (ERPs) time-locked to pseudoword cue and picture onset, focusing on memory related P300 and affect-related late positive potential (LPP) amplitudes. We examined neural classification of insomnia vs. healthy participants by employing time-resolved multivariate pattern analysis (MVPA).

**Results:** During encoding, HC exhibited larger P300 amplitudes to cues associated with negative than neutral pictures, whereas ID showed the reverse pattern with larger P300 to neutral than negative cues. HC exhibited greater picture-elicited P300s and LPP for negative than neutral pictures, whereas ID showed significantly smaller negative vs. neutral P300/LPP differences. Time-resolved multivariate decoding significantly distinguished ID from HC following picture onset, achieving 0.81 classification accuracy in held-out participants using leave-one-subject-out cross validation.

**Conclusions:** Insomnia is associated with alterations in neural processing implicating encoding of negative vs. neutral emotional memories, as evidenced by univariate ERPs and multivariate decoding analyses. Extending previous accounts focused on maladaptive memory consolidation among insomnia, these results delineated altered encoding processes as a potential contributor to emotional memory disturbances among insomnia and opened up new intervention opportunities.

**Statement of Significance:** Persistent negative memories contribute to the sustained negative affect in patients with insomnia, yet it remains unclear whether altered processing emerges when memories are formed. We found that during memory encoding, insomnia disorder was characterized by less differentiated neural responses to negative versus neutral memories. Neural activity patterns also distinguished individuals with insomnia from healthy controls, suggesting their potential utility in identifying clinically relevant markers. These findings extend current accounts beyond sleep-dependent consolidation and suggest that reduced neural differentiation between negative and neutral information during memory formation may represent a potential target for future intervention research. Future studies should determine whether these alterations predict the persistence of negative memories, change with treatment, or contribute to the development and maintenance of insomnia.

## Introduction

Insomnia is increasingly recognized as a global public health concern, affecting approximately 10-16% of adults and imposing substantial health and socioeconomic burdens worldwide^1^. Clinically, insomnia disorder is characterized by persistent difficulties in sleep initiation, maintenance, or early awakening^2^. Mounting evidence suggests that acute and chronic sleep disruptions are associated with maladaptive processing of the negative emotional memories. Particularly while healthy sleepers showed sleep-mediated dissipation of emotional memories, insomnia sleepers were associated with over-consolidation of negative or distressing memories that resist dissipation^3–8^. Despite of the accumulating evidence examining post-encoding memory consolidation, whether and how insomnia may show altered neural activities during the initial encoding of emotional experiences remains largely unexplored.

Insomnia sleepers showed maladaptive consolidation of emotional memories, as evidenced by persistence of emotional memories and their affective tone^5,7,9^. Behaviorally, compared to healthy controls (HC), individuals with insomnia disorder (ID) exhibited impaired positive and neutral memory, yet with preserved negative memory^10^. Furthermore, negative memories were less likely to dissipate over time in both memory content and affective tones among the ID, contrasting with the adaptive forgetting and alleviation of negative affect typically observed in HC^8^. Corroborating behavioral findings, neuroimaging studies have shown that compared to healthy sleepers, ID exhibited persistent emotion-related neural activity of the limbic circuitry when they recalled their emotional memories^7^. Together, these findings provide substantial evidence of abnormalities in the long-term consolidation of negative emotional memories in individuals with insomnia.

These consolidation abnormalities raise the possibility that disruptions in emotional memory processing may emerge as early as the encoding stage. Consistent with this possibility, prior studies have documented altered event-related brain potentials (ERPs) during emotional face encoding in insomnia. Compared with their respective healthy control groups, individuals with insomnia disorder showed larger P100 and P200 amplitudes, a less negative N170 amplitude, and prolonged P200 latency during neutral-face encoding^11^, whereas individuals with subclinical insomnia exhibited reduced P1 and late P3b but enhanced N170 amplitudes during the encoding of faces varying in emotional valence^12^. However, because both studies examined encoding in working-memory paradigms, the neurocognitive processes underlying the encoding of emotional episodes in insomnia remain unclear.

Examining potential neurocognitive abnormalities in emotional memory encoding is particularly critical, as encoding shapes how affect information is initially prioritized, evaluated, and transformed into memory traces that later undergo consolidation^13^. For instance, in healthy participants, greater amygdala-medial temporal lobe connectivity during the encoding of negative emotional pictures predicted better recollection of these emotional memories over time^14^. Thus, examining the neural dynamics of encoding may further clarify the neurocognitive mechanisms of emotional memory abnormalities along processing stages.

The present study recorded scalp electroencephalogram (EEG) during an emotional memory encoding task, in which ID and HC encoded aversive and neutral images paired with pseudoword (i.e., cues). EEG’s high temporal resolution is well suited for tracking temporal neurodynamic during emotional memory encoding^15,16^. Here, we focused on event-related potentials (ERPs) including the P300, which is closely linked to in-depth encoding and late positive potential (LPP), which is associated with affective processing and continued memory maintenance or elaboration. Viewing pictures elicit P300 that peaked during 300-600 ms time window post-stimulus, whereas the LPP may persist for several seconds and can be quantified into early (500 - 800 ms), middle (800 - 1400 ms), and late (1400 - 3000 ms) intervals^17,18^. During emotional encoding, both positive and negative stimuli typically elicit larger P300 amplitudes than neutral stimuli, reflecting enhanced attentional orienting and in-depth processing of emotional information^17,19^. Emotional stimuli then elicited a larger and more sustained LPP than neutral stimuli, indexing sustained attention to and elaborative processing of motivationally salient information ^20^. Greater LPP amplitudes during encoding have been observed for emotional items that are subsequently remembered rather than forgotten^21^. Thus, examining the P300 and LPP allows us to characterize complementary stages of emotional memory encoding, from the early prioritization of affectively salient stimuli to sustained engagement with these stimuli.

Beyond univariate ERPs, we aim to examine whether these valence-dependent EEG multivariate patterns during memory encoding would reliably distinguish individuals with insomnia from healthy sleepers. To this end, we conducted time-resolved multivariate pattern analyses (MVPA) to characterize distributed patterns of EEG across recording channels. By integrating univariate and multivariate evidence, the study sought to clarify alternations in emotional memory encoding in insomnia and their potential clinical relevance.

## Methods

### Participants

34 participants with insomnia disorder (ID; age, Mean ± SD, 24.94 ± 4.51 years; 23 females) and 35 healthy controls (HC; age: 23.91 ± 4.47 years; 23 females) were included in the current study. Participants were originally recruited as part of the study by Zeng et al.^8^. We focused on data from the emotional memory encoding task that have never been analyzed or reported before. All participants went through online questionnaire and telephone prescreening, with eligible participants followed by clinical interviews using the Diagnostic Interview for Sleep Patterns and Disorders (DISP)^22^ and the Mini-International Neuropsychiatric Interview (MINI)^23^. HC participants maintained a regular sleep schedule, with habitual bedtime before 2:00 am and sleep duration longer than 6 hours per night. For ID, the insomnia module in DISP was adapted to align with DSM-5 criteria for insomnia disorder. Exclusion criteria included: (1) any current or past neurological/psychiatric disorder; (2) any current sleep disorder (other than insomnia disorder); (3) chronic use of medication; (4) use of sleep medication during the prior 2 months; (5) shiftwork/intercontinental travels within 3 weeks including the experimental week. This study was approved by the Human Research Ethics Committee of the University of Hong Kong (EA1808012), and all participants provided written informed consent.

### Questionnaires

Eligible participants completed a series of self-report questionnaires during prescreening and initial visit assessing sleep-related characteristics and affective symptoms. Sleep and circadian functioning were assessed using the Reduced Morningness-Eveningness Questionnaire (r-MEQ)^24^, the Ford Insomnia Response to Stress Test (FIRST)^25^, the Pre-Sleep Arousal Scale (PSAS)^26^ and the Insomnia Severity Index (ISI)^27^. Affective symptoms were assessed using the Beck Depression Inventory-II (BDI-II)^28^ and the Beck Anxiety Inventory (BAI)^29^.

### Stimuli

Forty-eight affective images (24 negative, 24 neutral) were included from the International Affective Picture System (IAPS)^30^ and the Nencki Affective Picture System (NAPS)^31^. These images were randomly paired with 48 Chinese neutral pseudowords^32^.

#### Design and procedure

Detailed procedures for the full experimental protocol are described in Zeng et al.^8^. The present study focuses specifically on the emotional memory encoding task conducted during the pre-sleep encoding session. Participants were instructed to abstain from alcohol, caffeine, and daytime napping for at least 24 hours prior to the experiment.

During the pre-sleep encoding session (∼10:00 pm to 12:00 am), participants completed the **emotional memory encoding task**, programmed and administered using PsychoPy (version 2020.2.10). This encoding task consisted of learning and testing blocks administered in turn for 4 or 6 rounds until a minimum recall accuracy of 90% was reached (**Figure 1A**). All participants reached the 90% accuracy in four learning-testing rounds, except for one participant from the insomnia group who used 6 rounds and reached 80% accuracy. For this participant, only data from the first four rounds were included to ensure a consistent number of encoding repetitions across participants.

**Figure 1.**
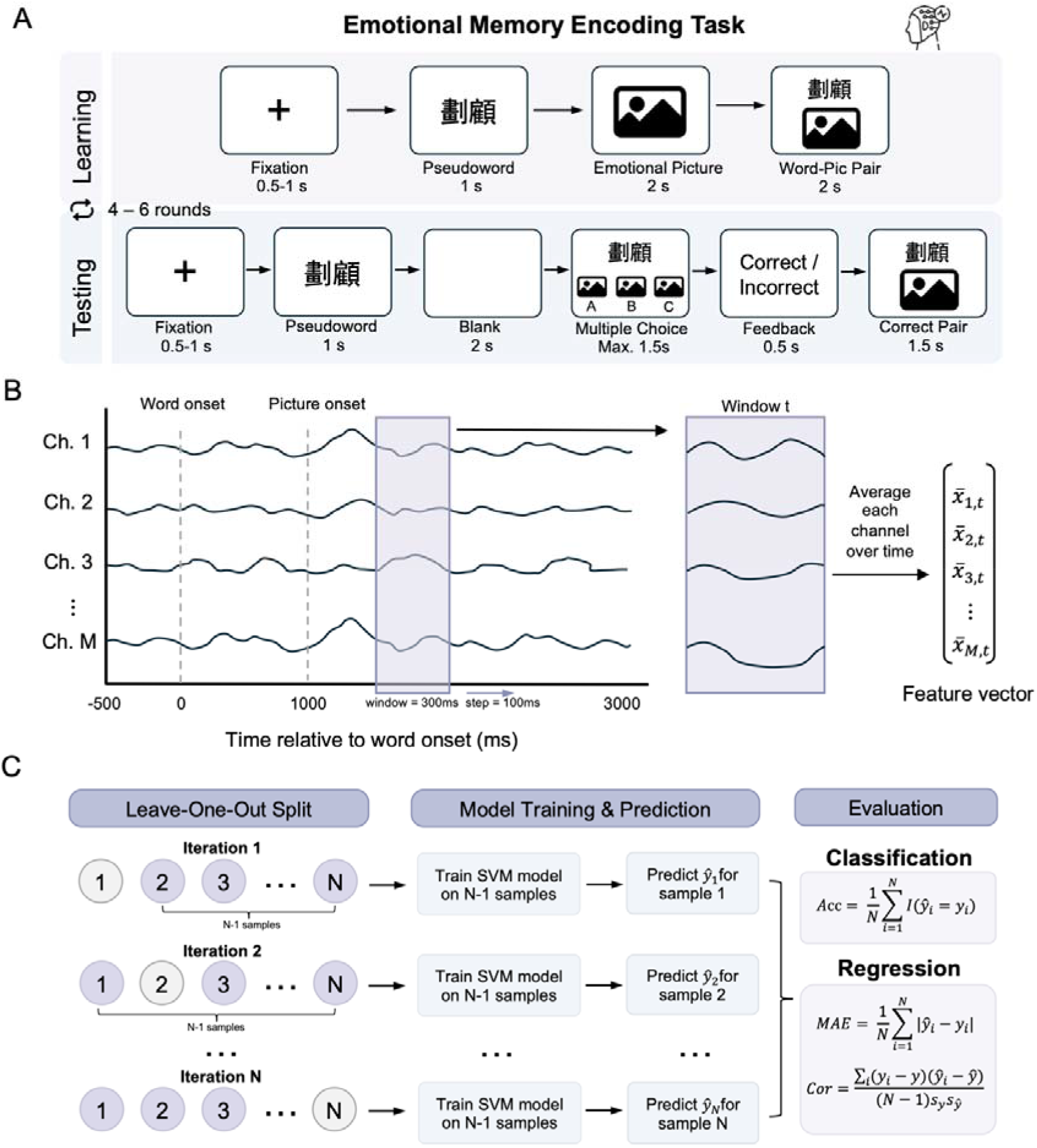
Experimental task paradigm and multivariate pattern analysis (MVPA) pipeline. (A) Emotional memory encoding task. In the learning block, participants encoded 48 pseudoword-picture associations. In the testing block, they retrieved the associated picture from a pseudoword cue and received feedback after response. (B) Feature vector extraction. Within each 300-ms window of a trial, EEG amplitude was averaged across time samples separately for each channel. The resulting channel means formed a single feature vector, with one entry per channel at window *t*. (C) MVPA pipeline. We conducted Leave-one-subject-out cross-validation (LOSO) procedure. In each iteration, one participant was held out for prediction while the remaining participants were used to train the Support Vector Machine (SVM) model. Classification was evaluated using accuracy (ACC), and regression using Mean Absolute Error (MAE) and correlation (Cor). The represents the true group label or true questionnaire scores for sample .

In each trial of the learning block, a fixation cross was first presented for 0.5-1 s, followed by a pseudoword for 1 s, an emotional picture for 2 s, and the pseudoword-picture pairing for 2 s (**Figure 1A**). Participants should remember and actively maintain the pseudoword-emotional picture associations. Trials were separated by a 1-s intertrial interval (ITI).

In each trial of the testing block, a fixation cross was presented for 0.5-1 s, followed by a pseudoword cue and a 2-s blank screen. Participants were instructed to actively recall the corresponding picture as soon as they saw the cue words. Participants were then presented with three images and were prompted to select the picture paired with the pseudoword within 1.5 s by pressing the corresponding response button. Failure to respond within this time window was scored as an incorrect response. All three options were drawn from the set of 48 pictures that participants had previously encoded, ensuring that successful responses depended on memory for the specific pseudoword–picture associations rather than familiarity. Feedback (correct/incorrect) was provided for 0.5 s, after which the correct pseudoword–picture pairing was presented for 1.5 s to reinforce the association. Trials were separated by a 1-s ITI.

#### EEG data recording

Continuous EEG data were recorded using a 64-channel cap (eego mylab, ANT Neuro, Germany) with electrodes positioned according to the 10 - 5 International System. The online sampling rate was 500 Hz, with CPz channel as the online reference and the impedance maintained below 20 kΩ during the recording.

#### EEG preprocessing

Only EEG data from the learning block, corresponding to memory encoding, were included in the present analysis. Data from the testing block were not analyzed. These data were first downsampled to 250 Hz and processed with a 50 Hz notch filter to suppress line noise interference, followed by bandpass filtering between 0.1 and 30 Hz. Unused channels (EOG, M1, M2) were then removed. Bad channels were detected visually, removed, and interpolated. The data were then rereferenced to the whole-brain average. Epochs were extracted from −2000 ms to 4000 ms relative to word cue onset, and bad epochs were visually detected and rejected manually. Independent Component Analysis (ICA) was applied to the 1 Hz high-pass filtered epoched data for ICA training. The ICA weight data was then projected back to the original epoched data, with components related to eye movements and muscle activity being identified and removed. Finally, an automatic peak-to-peak artifact rejection threshold of 100 µV was applied to exclude remaining artifacts. These preprocessing steps were implemented using Python (Version 3.12.7) and MNE-Python (Version 1.10.2). Out of 96 trials per valence condition, the mean number of retained epochs per participant was 80.07 (SD = 8.72) for the neutral condition and 80.27 (SD = 8.61) for the negative condition in the HC group. In ID group, the corresponding mean numbers of retained epochs were 79.32 (SD = 8.35) for the neutral condition and 79.43 (SD = 7.88) for the negative condition. Epoch numbers did not differ significantly between conditions (*F*(1,56) = 0.067, *p* = .796) nor groups (*F*(1,56) = 0.139, *p* = .711).

### ERP analyses

Preprocessed epochs from learning blocks were further segmented into −500 to 3000 ms epochs relative to word onset, and −500 to 0 ms pre-stimulus interval was used for baseline correction. ERP quantification and analyses followed relevant work^20,33^. Specifically, we focused on a pre-defined central-parietal electrode cluster, including CPz, CP1, CP2, CP3, CP4, P1, P2, P3, and P4. Mean amplitudes were extracted for the word-elicited P300, defined as 300-600 ms post-word-onset; the picture-elicited P300 (i.e., 1300-1600 ms post-word-onset) and LPP (1800-2500 ms).

### Multivariate Pattern Analysis (MVPA)

To characterize insomnia vs. healthy individual differences in multivariate neural activity during emotional memory encoding, we conducted participant-level classification and regression analyses over the time domain. For each participant, condition-specific ERPs were first computed by averaging across all trials separately for the negative and neutral conditions, resulting in two average ERPs for each participant, and channel. This condition-level ERP average would characterize stable participant-level neural signatures associated with emotional memory encoding while improving the signal-to-noise ratio of the ERPs. We next computed emotion-specific encoding neural activity by subtracting the neutral-condition ERP from the negative-condition ERP (i.e., difference waves) at each channel and time point. We focused on the negative-minus-neutral contrast because our primary question concerned emotion-specific encoding processes rather than general encoding-related activity.

Time-resolved features were obtained by averaging the negative-minus-neutral difference waves within overlapping 300-ms windows advanced in 100-ms steps. Averaging within each window provided a more stable estimate of participant-level neural activity by reducing the influence of transient sample-level fluctuations, whereas the 100-ms step allowed changes in the multivariate spatial pattern to be tracked over time. This parameterization was selected as a compromise between signal stability and temporal specificity, consistent with sliding-window approaches in time-resolved EEG decoding^34^. Comparable 300-ms windows advanced in 100-ms increments have also been used in previous EEG classification work^35^. For each window, the feature vector comprised the mean negative-minus-neutral amplitude at each channel, yielding a single mean value per channel. These channel-specific mean vectors were combined to form a feature vector that retained the channel dimension while collapsing the temporal dimension within the window. Independent models were trained and evaluated for every 300-ms sliding windows. Within each window, each participant was represented by a feature vector comprising the mean negative-minus-neutral ERP amplitude at each channel. Leave-one-subject-out cross-validation was then performed across participants: in each fold, the model was trained on all participants except one and tested on the held-out participant. This procedure was repeated until every participant had served once as the test participant, and performance for that window was calculated by aggregating the held-out predictions across iterations. The entire cross-validation procedure was repeated separately for every sliding window. To prevent data leakage, all feature processing steps listed below were performed only on the training data and then applied to the test set without modification. Specifically, these steps were consistent with previous neuroimaging and EEG classification studies, including (1) features were z-score standardized using the mean and standard deviation estimated from the training set^36^, and (2) PCA was performed on the standardized training data, retaining components that cumulatively explained at least 85% of the variance to reduce feature dimensionality^37^. The standardization parameters and PCA transformation derived from the training set were subsequently applied to the held-out participant. All models were implemented in Python (Version 3.12.7) using *scikit-learn* (Version 1.8.0).

We first examined whether emotion-related neural patterns could distinguish individuals with insomnia from healthy sleepers. A Support Vector Classifier (SVC) with a linear kernel was trained to predict group membership. Predictions for the held-out participants were aggregated across cross-validation iterations at each time window, and classification performance was quantified using accuracy, with cluster-based permutation tests correcting for multiple comparisons across time windows:

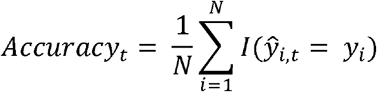

where *y_i_* and *ŷ_i,t_* denote the observed and predicted group labels, respectively, for participant *i* at time window *t* , and *N* denotes the total number of participants, *I* refers to the index function.

We next examined whether emotion-related neural patterns predicted individual differences in sleep and affective symptoms across the combined sample. Separate linear Support Vector Regression (SVR) models were used to predict ISI, BDI-II, BAI, MEQ and PSAS scores. For each questionnaire scores, regression performance was primarily quantified using Mean Absolute Error (MAE):

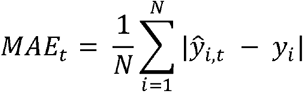

where *y_i_* and *ŷ_i,t_* represent the observed and predicted questionnaire scores, respectively. MAE reflects the average absolute difference between predicted and observed scores, with lower values indicating better predictive performance. Pearson’s correlation coefficient between predicted and observed scores was calculated at each time window, with higher positive values indicating better predictive performance.

The full decoding procedure was applied independently to all time windows, and statistical inference focused on the temporal profile of model performance rather than on a single preselected window.

### Statistical analyses

We first examined whether behavioral performance differed as a function of Group, Emotion, and their interaction. Analyses were conducted in R (Version 4.3.3)^38^ using the *lme4* (Version 1.1.36)^39^ and *lmerTest* (Version 3.1.3)^40^ packages. Trial-level accuracy was analyzed using a mixed-effects binomial logistic regression, whereas response times were analyzed using a linear mixed-effects model. Both models included Group (ID vs. HC), Emotion (negative vs. neutral), and their interaction as fixed effects. The initial random-effects structure included random intercepts for participants and items, together with a by-participant random slope for Emotion. For singular or near-singular fits, the random-effects structure was simplified according to the variance component responsible. When the item-level intercept variance was estimated at or near zero, the item random intercept was removed. When the variance of the by-participant Emotion slope was estimated at or near zero, the random slope was removed while retaining random intercepts for participants and items. The fixed-effects structure was retained throughout this procedure. When appropriate, post hoc pairwise comparisons of estimated means were conducted using the *emmeans* package (Version 1.11.1)^41^ in R, with p values adjusted for multiple comparisons using Tukey’s method. Our final models were:

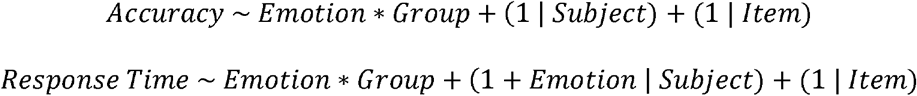

Furthermore, we examined whether individual differences in behavioral performance were associated with self-reported clinical and sleep-related questionnaire measures. Given our interest in within-group associations and the limited overlap between groups for several sleep-related questionnaire scores, the analyses were conducted separately in the ID and HC groups. For each group, separate linear mixed-effects models were fitted for each combination of behavioral outcome (accuracy and response time) and questionnaire measure (BAI, BDI-II, ISI, PSAS, and FIRST), yielding ten models per group. Each model included one questionnaire score as the predictor of interest and emotion as a covariate, with a participant-specific random intercept included to account for repeated observations. The model equations for the respective behavioral outcomes were as follows:

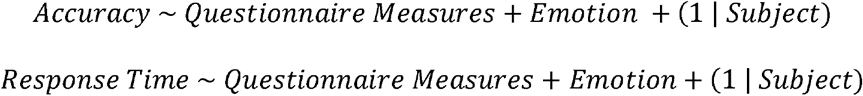

Multiple-comparison correction was conducted separately for each diagnostic group and behavioral outcome. Specifically, the five questionnaire-behavior slope tests were treated as one hypothesis family and corrected using the Benjamini-Hochberg false discovery rate procedure. Both uncorrected and FDR-adjusted p values are reported, with statistical significance determined using the FDR-adjusted values.

We conducted a sensitivity analysis by excluding the participant who did not meet the 90% accuracy criterion within four rounds. This analysis yielded conclusions consistent with those of the main analysis, with detailed results reported in the Supplementary Materials. Unless otherwise noted, the results reported in the main text are based on analyses that included this participant.

For EEG responses, we first examined whether ERP amplitudes showed corresponding differences by group and emotional valence. Separate linear mixed-effects models were fitted to the trial-level mean amplitudes of the word-evoked P300, picture-evoked P300, and picture-evoked LPP. These models included the same fixed-effects structure and followed the same initial random-effects specification and model-simplification procedure as the behavioral models. Our final models were:

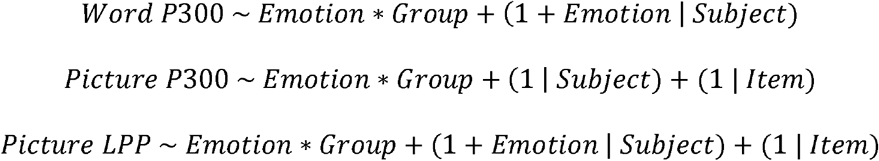

After characterizing these group- and condition-level effects, we examined whether individual differences in ERP amplitudes were associated with behavioral outcomes. Linear mixed-effects models were fitted with ERP amplitude, group, and their interaction as fixed effects, while controlling for emotion and accounting for repeated observations using a participant-specific random intercept. The model equation structure was as follows:

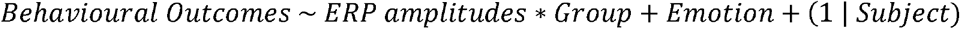

Multiple-comparison correction was conducted separately for response time and accuracy, as these represented distinct, prespecified behavioral outcomes. Within each outcome, the three ERP-by-group interaction tests, corresponding to word P300, picture P300, and picture LPP, were corrected using the Benjamini-Hochberg false discovery rate (FDR) procedure. For ERP measures showing a significant FDR-corrected interaction, group-specific simple slopes were subsequently estimated to characterize the association within each group. The *p* values for all follow-up simple-slope tests conducted for a given behavioral outcome were adjusted together using the FDR procedure.

Finally, time-resolved group classification and regression performance was evaluated against their respective null expectations using cluster-based permutation tests, thereby controlling for multiple comparisons across time^34,42^. For classification, accuracy was tested against the chance level of 0.50 at each time window. For regression, Pearson correlations between observed and EEG-predicted questionnaire scores were tested against zero. Candidate temporal clusters were defined as contiguous time windows exceeding an uncorrected cluster-forming threshold of *p* < .05, and cluster mass was calculated as the sum of the *t*-statistics across all time windows within each cluster. A sign-flipping procedure with 1,000 permutations was used to construct the null distribution. In each permutation, the signs of the null-centered time-resolved performance values were randomly flipped, and the maximum cluster mass was retained. Cluster-level *p* values were obtained by comparing the observed cluster masses with this null distribution. Clusters with cluster-corrected *p* < .05 were considered statistically significant. Across all statistical analyses, two-tailed *p* values below .05 were considered statistically significant.

## Results

### Group differences in Self-reported clinical and sleep-related measures

We first examined whether the HC and ID differed in demographical characteristics. Results showed they did not show significant difference in in age (*W* = 514.00, *p* = .333) or gender distribution, χ²(1) = 0.03, *p* = .865. Compared with HC, participants with ID reported significantly greater insomnia severity as measured by ISI, more severe depressive and anxiety symptoms (BDI-II and BAI), greater sleep reactivity (FIRST), and higher pre-sleep arousal (PSAS; all *p*s < .001). The ID group also had lower r-MEQ scores than healthy controls (*W* = 814.00, *p* = .008), indicating a stronger evening preference, and the distribution of chronotype categories differed significantly between groups, χ²(2) = 8.24, *p* = .016. Full descriptive statistics are presented in **Table S1**.

### Insomnia sleepers showed better encoding performance than healthy controls

We next examined our critical question: whether HC and ID showed different performance in emotional memory encoding. For memory accuracy, we found a Group main effect that the ID group (*M* = 0.91, *SE* = 0.01) had significantly higher accuracy than the HC across neutral and negative memories (*M* = 0.88, *SE* = 0.01; *B* = 0.29, *SE* = 0.13, *p* = .023). There was also a significant main effect of Emotion with accuracy higher for neutral stimuli (*M* = 0.90, *SE* = 0.01) than for negative stimuli (*M* = 0.88, *SE* = 0.01), *B* = −0.21, *SE* = 0.08, *p* = .007. There was no significant Group × Emotion interaction (*B* = 0.03, *SE* = 0.11, *p* = .803, Figure 2A).

**Figure 2.**
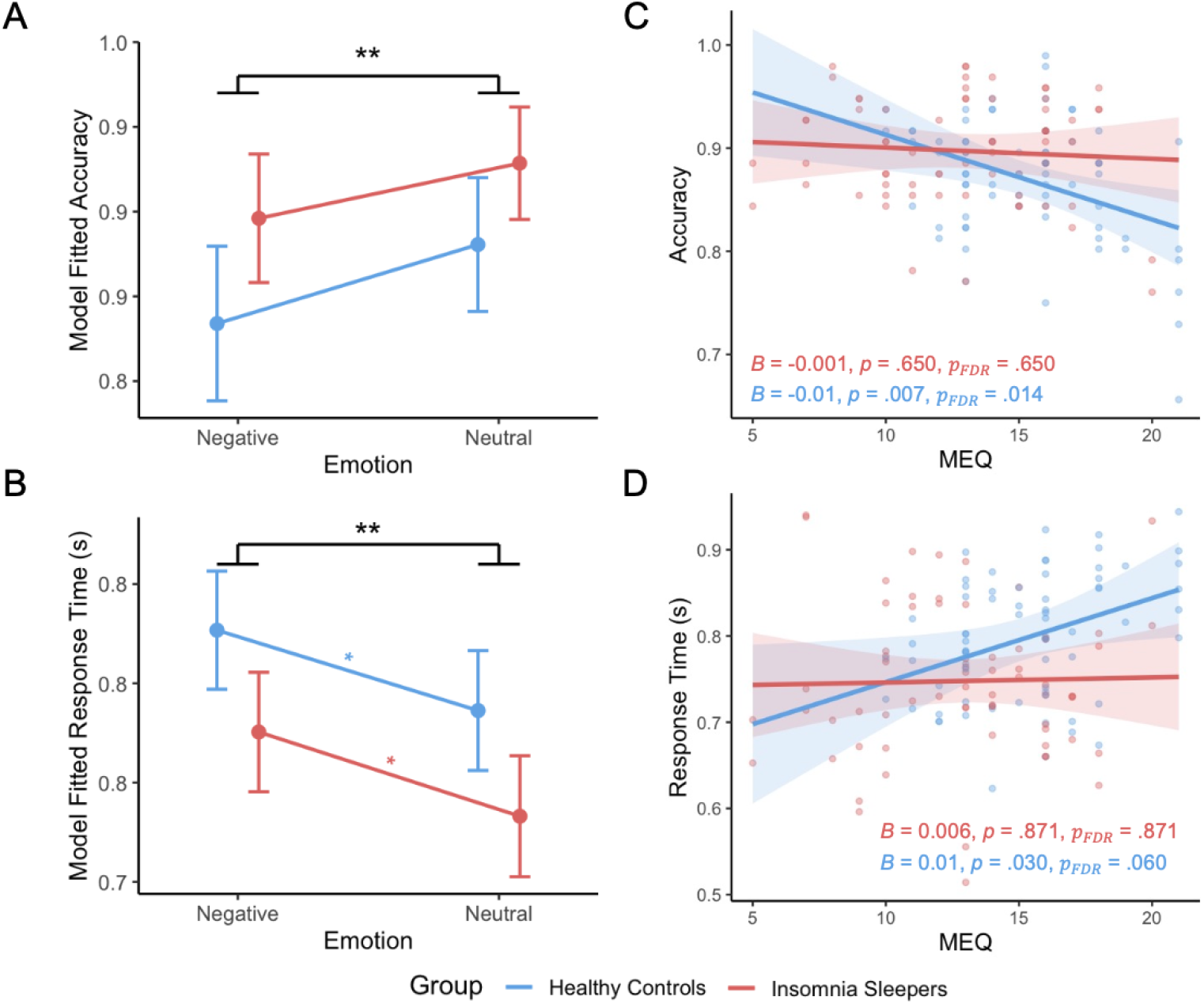
Behavioral Performances and their correlations with Morningness-Eveningness Questionnaire (MEQ). Model-fitted accuracy (A) and response time (B) from trial-level linear mixed effect models with Group and Emotion as fixed effects. Model-fitted associations between accuracy and MEQ (C), and between response time and MEQ (D). Asterisks indicate statistical significance (* *p* < 0.05, ** *p* < 0.01, and *** *p* < 0.001).

For response time (RT), consistent with findings of accuracy, the ID group were faster in response speed (*M* = 0.76, *SE* = 0.01) than HC (*M* = 0.81, *SE* = 0.01), *B* = −0.05, *SE* = 0.02, *p* = .005. There was also a significant Emotion effect, (*B* = 0.04, *SE* = 0.01, *p* < .001), such that responses to negative stimuli (*M* = 0.80, *SE* = 0.01) were slower than responses to neutral stimuli (*M* = 0.76, *SE* = 0.01). The Group × Emotion interaction was not significant (*B* = 0.002, *SE* = 0.001, *p* = .827, **Figure 2B**). Sensitivity analyses confirmed the robustness of the results reported above (**Table S2**). Together, these results indicated that ID showed higher accuracy and faster response speed than HC during the testing session.

Given the between-group differences in chronotypes, we next fitted linear mixed-effects models to examine associations between MEQ and behavioral performances, with emotion included as controlled variable, a subject-specific random intercept to account for repeated observations and healthy group was taken as reference group. For accuracy, MEQ was negatively associated with accuracy, *B* = −0.01, SE = 0.003, *t*(65) = −2.79, *p* = .007, *p_FDR_* = .014, indicating that greater morningness were associated with lower accuracy among the healthy sleepers (**Figure 2C**). In the ID group, the association between MEQ and accuracy was not significant, *B* = −0.001, SE = 0.002, *t*(65) = −0.46, *p* = .650, *p_FDR_*= .650. The MEQ × group interaction did not reach statistical significance, *B* = 0.01, SE = 0.004, *t*(65) = 1.88, *p* = .064, *p_FDR_* = .111. For RT, MEQ showed a nominal positive association, *B* = 0.01, SE = 0.004, *t*(65) = 2.21, *p* = .030, but this association did not survive FDR correction, *p_FDR_* = .060. The direction of the estimate suggested a tendency for greater morningness, indicated by higher MEQ scores, to be associated with slower responses among healthy sleepers (**Figure 2D**). In the ID group, the association between MEQ and RT was not significant, *B* = 0.0005, SE = 0.003, *t*(65) = 0.164, *p* = .871, *p_FDR_* = .871. The MEQ × group interaction was not significant, *B* = −0.01, SE = 0.006, *t*(65) = −1.62, *p* = .111, = .111. Sensitivity analysis again confirmed the robustness of these results (**Table S3**). Taken together, the poorer encoding performance observed among healthy participants with a stronger morning preference is consistent with the possibility that evening testing occurred outside their preferred time of day.

### Association between clinical and sleep-related measures and behavioral performance

We further conducted linear mixed-effects analyses to examine whether self-reported clinical and sleep-related questionnaire measures were associated with behavioral performance, while controlling for emotion and accounting for repeated observations within participants. After FDR correction, no questionnaire scores were significantly associated with RT or accuracy in either the ID or HC group, although greater anxiety and insomnia severity tended to be associated with longer response times (see **Figure S1 & S2 and Table S4 & S5**).

### Distinct encoding-ERPs between insomnia and healthy sleepers

To examine ERPs during the encoding of pseudoword-picture associations involving negative versus neutral pictures, we extracted amplitudes of three emotional memory-related ERP components: pseudoword-elicited P300, picture-elicited P300, and LPP (**Figure 3A**). For each component, trial-level amplitudes were analyzed using linear mixed-effects models with Group, Emotion, and their interaction as fixed effects, and both participant and item as random intercepts (see Details in Methods).

**Figure 3:**
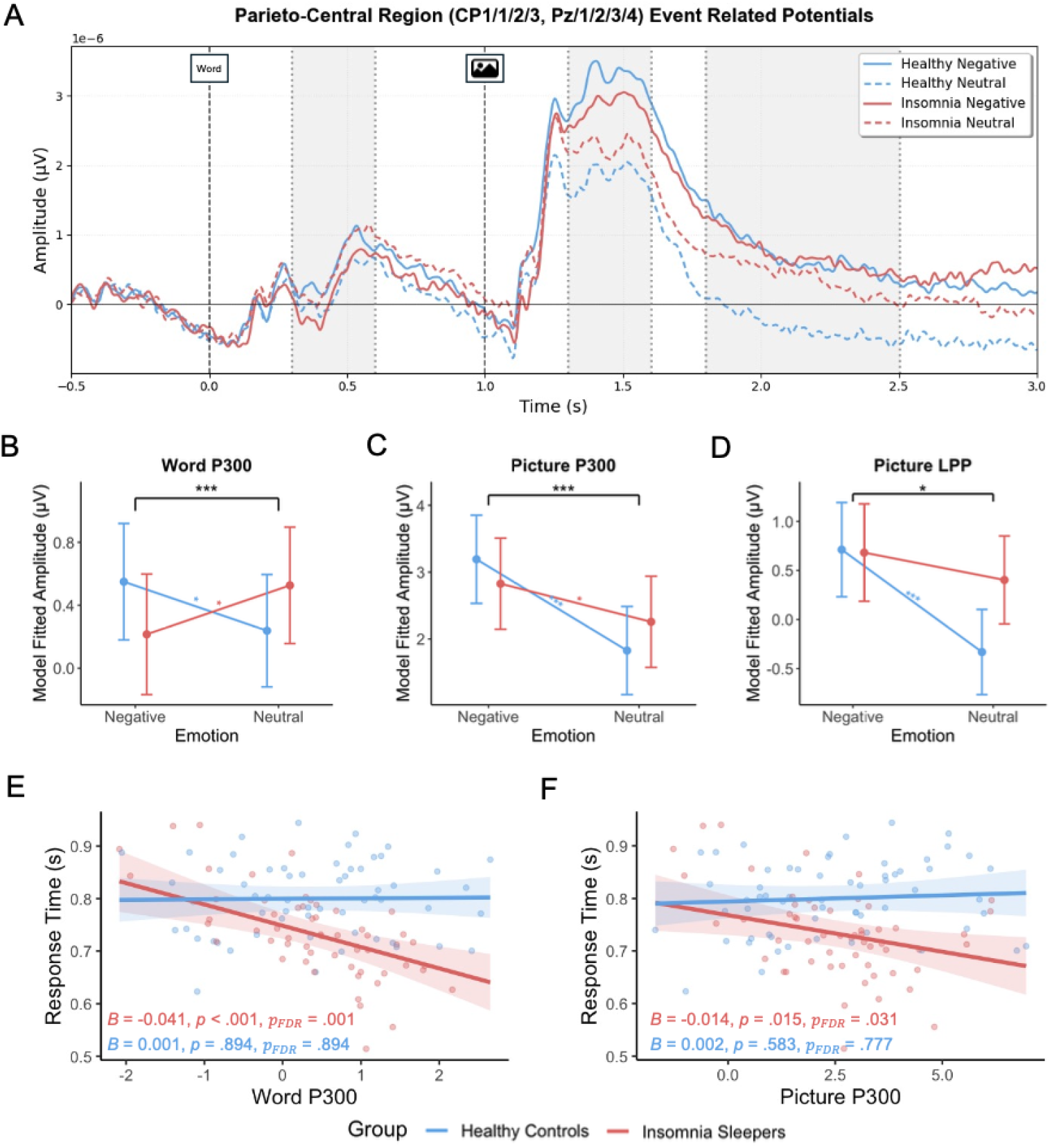
Event-related potentials during emotional memory encoding. (A) Grand-average ERP waveforms over the parieto-central region for negative and neutral picture associations in healthy controls and insomnia sleepers. Vertical dashed lines indicate pseudoword onset and emotional-picture onset. Shaded regions indicate the time windows used for ERP analyses. Model-fitted amplitudes for word P300 (B), picture P300 (C) and picture LPP (D). Model predicted associations between response time with word P300 (E), and picture P300 (F). Asterisks indicate statistical significance (* *p* < 0.05, ** *p* < 0.01, and *** *p* < 0.001).

For pseudoword-elicited P300, there was a significant Group × Emotion interaction, (*B* = 0.62, *SE* = 0.16, *p* < .001; **Figure 3B**). Post hoc tests showed opposite emotional effects between the two groups: The HC group showed significantly higher P300 amplitude for pseudowords associated with negative pictures (*M* = 0.55, *SE* = 0.19) than for those associated with neutral pictures (*M* = 0.24, *SE* = 0.18), *t*(56.11) = 2.79, *p_tukey_* = .035. In contrast, the ID group showed significantly higher amplitude for pseudowords associated with neutral pictures (*M* = 0.53, *SE* = 0.19) than for those associated with negative pictures (*M* = 0.22, *SE* = 0.20), *t* (57.28) = −2.69, *p_tukey_* = 0.045. We found no significant Group (*t*(56.34) = −0.091, *p* = .928) nor Emotion effect (*t*(56.71) = −0.001, *p* = .999). These results indicated a reversal in the emotional modulation of pseudoword-elicited P300 amplitudes across groups.

For picture-elicited P300, the results revealed a significant main effect of Emotion, indicating larger P300 amplitudes for negative (*M* = 3.10, *SE* = 0.25) relative to neutral stimuli (*M* = 2.04, *SE* = 0.25) across both groups (**Figure 3C**), *B* = 0.97, *SE* = 0.17, *p* < .001. The model revealed a significant Group × Emotion interaction (*B* = −0.80, *SE* = 0.24, *p* < .001), indicating that the negative-neutral difference in P300 amplitude was significantly smaller in ID than HC. Specifically, post-hoc tests showed that negative pictures elicited higher P300 amplitudes than neutral pictures in both groups, but the difference was larger in HC (estimated difference = 1.37, *t*(102.06) = 6.77, *p_tukey_* < .001) than in participants with ID (estimated difference = 0.57, *t*(113.85) = 2.75, *p_tukey_*= .035). We found no significant main effect of Group (*t*(56.18) = 0.071, *p* = .944).

Finally, for picture LPP, we found a main effect of Emotion, *B* = 0.66, *SE* = 0.18, *p* < .001, with negative picture elicited significantly higher LPP than neutral picture. We also found a significant Group × Emotion interaction, *B* = −0.77, *SE* = 0.29, *p* = .011. Post-hoc comparison demonstrated that HC showed higher amplitude for negative stimuli (*M* = 0.71, *SE* = 0.25) than for neutral stimuli (*M* = −0.33, *SE* = 0.22), *t*(54.36) = 4.50, *p_tukey_* < .001. However, the ID group showed no significant difference in LPP amplitude between negative (*M* = 0.68, *SE* = 0.25) and neutral pictures (*M* = 0.40, *SE* = 0.23), *t*(56.85) = 1.17, *p_tukey_* = .651 (**Figure 3D**). Post hoc comparisons further indicated no significant differences between HC and ID for either negative stimuli (*M* = −0.03, *SE* = .33), *t*(57.18) = −0.09, *p_tukey_* = 1.0, or neutral stimuli (*M* = 0.73, *SE* = 0.30), *t*(57.52) = 2.46, *p_tukey_* = .07. This indicated that the two groups did not differ on negative stimuli, whereas there was a trend toward higher scores in the ID group than in the HC group on neutral stimuli. We did not find significant main effect of Group (*t*(56.77) = 1.255, *p* = .214). Thus, the continued emotional modulation of the picture-elicited LPP was evident in HC but was not statistically reliable in ID.

Together, these findings indicate altered emotion-related neural differentiation during encoding in participants with insomnia. Relative to healthy controls who exhibited larger P300 to negative than to neutral pseudoword cues, participants with insomnia showed a reversed emotion-related pattern in the word-elicited P300, and attenuated negative-neutral differentiation in the picture-elicited P300 and LPP.

### Brain-behavior relationships differed by group and stimulus condition

To examine whether ERP amplitudes were associated with behavioral performance and whether these associations differed between HC and ID, we fitted linear mixed-effects models predicting accuracy and RT from word P300, picture P300, and picture LPP amplitudes, in which emotion was included as a control variable. ID was specified as the reference group so that the ERP-amplitude coefficient represented the association between ERP amplitude and behavioral performance within the ID group.

The association between word P300 amplitude and RT differed significantly between the insomnia and healthy groups with emotion controlled, *B* = 0.042, *SE* = 0.014, *t*(102.69) = 3.067, *p* = .003, *p_FDR_*= .008. Follow-up simple-slope analyses showed a significant negative association in the insomnia group, *B* = −0.041, *SE* = 0.011, *t*(94.72) = −3.692, *p* < .001, *p_FDR_* = .001. No significant association was observed in the healthy group, *B* = 0.001, *SE* = 0.007, *t*(106.39) = 0.134, *p* = .894, *p_FDR_* = .984 (**Figure 3E**). Thus, larger word P300 amplitudes were associated with faster RTs among individuals with insomnia.

The association between picture P300 amplitude and response time also differed significantly between groups, *B* = 0.016, *SE* = 0.006, *t*(102.90) = 2.534, *p* = .013, *p_FDR_* = .019. In the insomnia group, picture P300 amplitude was negatively associated with RT, *B* = −0.014, *SE* = 0.006, *t*(94.72) = −2.464, *p* = .015, *p_FDR_* = .031, indicating that larger picture P300 amplitudes were associated with faster responses. This association was not significant in the healthy group, *B* = 0.002, *SE* = 0.004, *t* = 0.551, *p* = .583, *p_FDR_* = .777 (**Figure 3F**).

In contrast, the association between picture LPP amplitude and RT did not differ significantly between groups, *B* = 0.007, *SE* = 0.007, *t*(74.01) = 1.058, *p* = .294, *p_FDR_* = .294. The association between picture LPP and RT was not significant in either the insomnia group B = −0.002, SE = 0.01, t(74.46) = −0.404, p = .687, *p_FDR_* = 0.825, or in the healthy group, B = 0.005, SE = 0.005, t(79.00) = 1.069, p = .288, *p_FDR_* = .576. Additionally, we found no significant ERP Amplitude-accuracy associations (all *p_FDR_s* > .234, **Figure S3**).

Together, these findings suggest that the ERP-behavior relationship was selective to P300-RT associations: larger picture and word P300 amplitudes were associated with shorter RTs in the insomnia group, and these negative associations were significantly attenuated in healthy controls, whereas no reliable associations were observed for picture LPP or accuracy.

### Neural patterns distinguish individuals with insomnia from healthy sleepers

While the ERP analyses described above focused on predefined components and parieto-central electrodes, they may not fully capture the temporal evolution of scalp EEG patterns across the whole brain during emotional memory encoding. We therefore conducted time-resolved MVPA to capture potential between-group differences in scalp ERP patterns implicating emotional memory encoding (**Figure 1B**). Group-level classification tested whether these ERP patterns would distinguish individual healthy sleepers from individuals with insomnia. Complementary regression analyses examined whether the same EEG patterns tracked continuous variation in insomnia symptom severity. In particular, we used the emotion-specific ERP (i.e., negative minus neutral picture ERP) as feature, allowing the decoding analysis to isolate neural patterns associated with emotional processing while controlling for idiosyncratic sensory and cognitive responses. The results of using negative and neutral picture-elicited ERPs as features are provided in **Figure S6.**

Time-resolved classification of whole-brain ERP patterns successfully distinguished insomnia from healthy sleepers during the picture viewing period (**Figure 4A**) but not during processing of pseudoword. Cluster-based permutation test identified a significant above-chance cluster from 0.90 to 2.50 s (cluster-corrected *p* = .001). At the peak classification window (1.10-1.40 s), where the accuracy was 0.81, the confusion matrix showed that 26 healthy controls and 21 participants with insomnia were correctly classified, whereas 4 healthy controls were misclassified as having insomnia and 7 participants with insomnia were misclassified as healthy controls (**Figure 4D**). The area under the receiver operating characteristic curve (AUC) was 0.829 within the same time window, demonstrating trade-offs between sensitivity and specificity across classification thresholds (Supplementary Figure 3 A and B). Together, these findings demonstrate reliable differentiation between the two groups, although classification was somewhat more accurate for healthy controls than for participants with insomnia.

**Figure 4:**
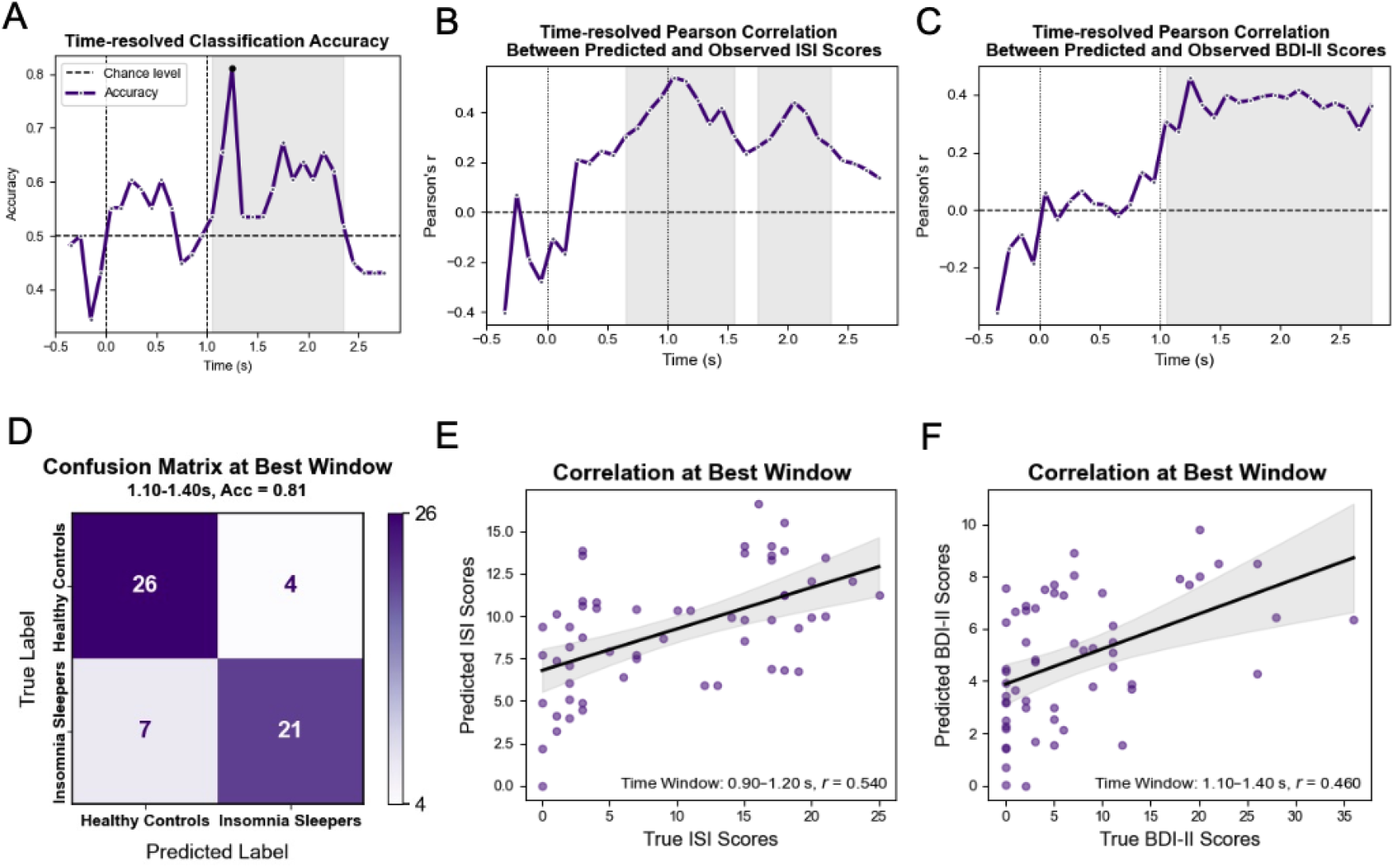
**Time-resolved decoding of group labels and symptom severity. (**A) Time-resolved classification accuracy for distinguishing insomnia sleepers from healthy controls. The gray-shaded area indicates the significant cluster identified by cluster-based permutation tests. Time-resolved correlations between observed and predicted symptom scores for ISI (B) and BDII (C). Gray-shaded areas indicate significant clusters. (D) Confusion matrix at the best classification window. Scatter plots showing observed versus predicted ISI (E) and BDII (F) scores at the best prediction window. Lines indicate fitted regression slopes with 95% confidence intervals.

We further examined whether scalp EEG patterns could predict individual differences in insomnia and affective symptom severity. Using time-resolved regression, we predicted participants’ ISI, BDI-II, BAI, MEQ and PSAS scores from EEG activity within each time window and then correlated the predicted scores with their corresponding ground-truth scores.

For ISI scores, prediction performance was significantly above chance in two temporal clusters across before and after the picture onset, 0.65 to 1.55 s (cluster-corrected *p* = .014) and 1.75 to 2.35 s (cluster-corrected *p* = .041, **Figure 4B**). To quantify the relationship between predicted and observed ISI scores, we extracted EEG activity from the first significant cluster within the 0.90-1.20 s time window. The EEG-derived ISI predictions showed a significant positive correlation with the ground-truth ISI scores (*r*(56) = 0.540, *p* < .001, **Figure 4E**). Additionally, MAE generally decreased over time and reached its minimum of approximately 5.43 in the 0.90-1.20 s window, corresponding to the early stage of emotional picture viewing and indicating the best predictive performance during this interval. Prediction error subsequently increased across the later time windows (**Figure S4C**).

For BDI-II scores, a significant cluster was identified from 1.05 to 2.75 s (cluster-corrected *p* = .001, **Figure 4C**), indicating a later and more sustained increase in prediction performance. Within this cluster, performance peaked in the 1.10-1.40 s window, *r*(56) = .460, *p* < .001 (**Figure 4F**). Additionally, MAE declined relative to the early windows but reached its minimum later, at approximately 5.41 in the 1.60-1.90 s window, corresponding to a later stage of emotional picture processing (**Figure S4D**).

For MEQ scores, a significant cluster was found from 0.85 to 2.45 s (cluster-corrected *p* = .001). Prediction performance was not significant for either BAI or PSAS (**Figures S5)**.

Together, these results indicate that emotion-specific EEG activity contained temporally specific information about both diagnostic group labels and individual symptom severity.

## Discussion

The present study demonstrated altered neural dynamics during emotional memory encoding in participants with insomnia using event-related potentials (ERPs). Specifically, while healthy controls showed larger P300 and LPPs to negative than neutral memories, such differences became smaller among insomnia sleepers. Notably, whole-brain ERP patterns reliably differentiated insomnia from healthy sleepers, achieving highest accuracy of 0.81 for individual classification using time resolved multivariate pattern analyses. Altered neural processing during encoding contributed to faster recognition of aversive memories among insomnia sleepers. Together, these findings demonstrated that altered emotional processing biased the initial encoding phase among insomnia individuals, which may influence subsequent sleep consolidation and contribute to long-term emotional dysregulation^8^.

Central to our research question, the ERP findings provided direct evidence of group differences in neural processing during emotional memory encoding. During pseudoword-cue viewing, the valence of the associated picture modulated P300 amplitudes, suggesting that initially neutral pseudowords acquired affective significance through associative learning^43,44^. Crucially, the direction of this modulation differed between groups. Healthy controls showed larger P300 amplitudes for pseudowords associated with negative than neutral pictures, whereas participants with insomnia showed the reverse pattern, with larger P300 amplitudes for neutral-associated pseudowords. This crossover pattern in the insomnia group may reflect altered processing of neutral-associated cues. Previous work suggests that insomnia-related biases can also emerge in response to neutral or ambiguous stimuli. For example, individuals with clinically significant insomnia symptoms showed altered evaluations of neutral faces^45^, while poor sleepers were more likely to assign threat-related interpretations to ambiguous scenarios than normal sleepers ^46^. Taken together, these findings suggest that insomnia may involve altered evaluative processing of cues that are neutral or weakly affective.

During subsequent picture viewing, negative pictures elicited larger P300 and LPP amplitudes than neutral pictures in both groups, consistent with previous findings for aversive stimuli^18,47^. This pattern reflects preferential attention and sustained elaborative processing of emotionally salient information^48,49^. More critically, the picture-elicited P300 and LPP converged to reveal reduced negative-neutral differentiation in ID, indicating diminished emotional selectivity during both early attention allocation and sustained maintenance stages of picture processing. Specifically, the ID group showed attenuated differentiation between negative and neutral pictures, reflected in a smaller negative-neutral P300 difference and the absence of emotion effect in LPP as observed in HC. Our findings are consistent with prior findings that following acute sleep deprivation, participants showed reduced neural differentiation between negative and neutral distractors in amygdala BOLD activity and occipital ssVEP amplitudes. This reduction was driven primarily by increased processing of neutral distractors rather than by reduced processing of negative distractors^50^. Thus, the sleep disturbance may compromise the selectivity of affective processing, making neutral stimuli more salient and prioritized for processing as their negative counterparts^50^. Taken together, these ERP findings suggest that insomnia is associated with less selective allocation of processing resources that extends across both early attentional and later sustained evaluative stages of emotional encoding.

Complementing the univariate findings, time-resolved MVPA showed that insomnia-related alterations in emotional encoding were also expressed in scalp ERP multivariate patterns. Using negative-minus-neutral ERP difference waves to isolate emotion-specific processing, the classifier distinguished individuals with insomnia from healthy controls, with group differences emerging most clearly after the emotional picture onset. This extends prior classification work based on resting-state and sleep EEG^51–54^, indicating that clinically relevant neural signals can be detected during emotional memory encoding. Importantly, these encoding-related neural patterns also tracked symptom severity, thus extending previous resting-state prediction work^55^. Specifically, individual differences in insomnia severity were predicted from neural patterns during early and later picture-processing intervals, indicating initial attentional engagement and sustained elaborative processing, respectively. Depression symptoms were likewise predicted from emotion-specific EEG activity. Given the substantial clinical overlap between insomnia and depressive symptoms^56–58^, prediction of both scores may reflect shared symptom variance rather than disorder-specific neural signatures. While these results may provide transdiagnostic information about clinically relevant symptom; future research shall use independent, diagnostically diverse samples to establish specificity of different psychiatric disorders and clinical utility of task-related neural activity.

Contrary to behavioral studies linking insomnia-related symptoms to poorer episodic and working memory performance^52,59,60^, the current study showed that individuals with insomnia disorder responded faster when recognizing negative memories than healthy controls. One possible explanation is the alignment between experimental timing and participants’ chronotype. During the evening encoding task, individuals with insomnia disorder’s evening preference may have supported greater alertness and response readiness, whereas healthy controls with a stronger morning preference may have experienced greater evening sleepiness^61^. Consistent with this account, stronger morning preference among healthy controls was associated with slower responses, suggesting that they were behaviorally disadvantaged under the evening testing schedule^62,63^. Thus, the observed group-level pattern may reflect the combined influence of experimental timing and chronotype, rather than a general cognitive advantage associated with insomnia.

Limitations should be considered. First, using only negative and neutral pictures precluded determining whether the effects were specific to negative valence or reflected broader salience processing. Future studies should include positive stimuli, given evidence of altered responses to positive material in insomnia^64,65^. Second, evening-only testing may have confounded group differences with chronotype-testing-time alignment. Hence, testing time should be counterbalanced or individualized by chronotype. Third, future research shall consider recording concurrent physiological indices, including electrodermal, cardiac, and resting-state EEG measures, to provide a more comprehensive of physiological and cognitive arousal associated with emotional memory.

In sum, our findings indicate that insomnia-related differences in emotional memory are evident during waking encoding, before sleep-dependent consolidation occurs. Because encoding shapes the memory traces on which consolidation operates^66^, alterations at this stage may influence subsequent emotional memory processing, extending consolidation-centered accounts toward a multistage framework for insomnia disorder. More broadly, this encoding-level account bears transdiagnostic and clinical relevance, given the role of maladaptive emotional memories across affective disorders and memory updating in psychotherapy^67,68^. Translationally, the present findings identified maladaptive encoding as a potential intervention target for reducing persistent cognitive and emotional disturbances in insomnia.

## Acknowledgment

We thank Dr. Tao Xia and Yuqi Zhang for their assistance in data analysis. AI tool (ChatGPT) was used to improve writing clarity and provide coding assistance for data analyses. The authors have reviewed all content and take full responsibility for the manuscript.

## Author contribution

S. M.: conceptualization, formal analysis, software, methodology, writing – original draft, writing – review & editing, and visualization; S. Z.: conceptualization, investigation, data curation, and writing – review & editing; D.C.: formal analysis, methodology, writing – original draft, and writing – review & editing; S.L.: writing – review & editing; X.H.: conceptualization, writing - original draft, writing - review & editing, supervision, project administration, and funding acquisition.

## Data and code availability

Pre-processed data and statistical analysis scripts will be made available on the GitHub upon publication.

