## Supplementary material for "Distinct Neural Dynamics in Emotional Memory Encoding Between Insomnia and Healthy Sleepers": Table S1, Table S2, Table S3, Table S4, Table S5, Figure S1, Figure S2, Figure S3, Figure S4, Figure S5, Figure S6

Sen Mu^1^, Shengzi Zeng^2,3^, Danni Chen^1*^, Shirley X. Li^1^, Xiaoqing Hu^1,4,*^

^1^, Department of Psychology, The University of Hong Kong; Hong Kong SAR, China

^2^, Center for Sleep and Cognition, Department of Psychiatry, Beth Israel Deaconess Medical Center; Boston, MA, US

^3^, Division of Sleep Medicine, Harvard Medical School; Boston, MA, US

^4^, HKU-Shenzhen Institute of research and Innovation, Shenzhen, China

***Corresponding Authors:**

Xiaoqing Hu, Email: [xiaoqinghu@hku.hk](mailto:xiaoqinghu@hku.hk)

Department of Psychology, The University of Hong Kong

Danni Chen, Email: dnchen@connect.hku.hk

Department of Psychology, The University of Hong Kong

**Table S1**. Group differences in self-reported clinical and sleep-related measures

|  | **Healthy**  **(N = 35)** | **Insomnia**  **(N = 34)** | **Test Statistics** |
| --- | --- | --- | --- |
| **Age** (Mean ± S.D.) | 23.91 ± 4.47 | 24.94 ± 4.51 | *W* = 514.00, *p* = 0.333 |
| **Gender** |  |  |  |
| Male, n (%) | 12 (34.29%) | 11 (32.35%) | $\chi^{2}$(1) = 0.03, *p* = 0.865 |
| Female, n (%) | 23 (65.71%) | 23 (67.65%) |  |
| **Insomnia Severity Index (ISI)** | 2.97 ± 2.47 | 17.15 ± 3.62 | *W* = 0.00, *p* < 0.001 *** |
| **Beck Depression Inventory-II (BDI-II)** | 1.89 ± 2.61 | 13.65 ± 9.35 | *W* = 56.00, *p* < 0.001 *** |
| **Beck Anxiety Inventory (BAI)** | 2.17 ± 3.05 | 11.32 ± 7.95 | *W* = 108.50, *p* < 0.001 *** |
| **Ford Insomnia Response to Stress Test (FIRST)** | 15.83 ± 4.19 | 22.91 ± 4.70 | *W* = 154.00, *p* < 0.001 *** |
| **Pre-Sleep Arousal Scale (PSAS)** | 19.57 ± 3.36 | 34.50 ± 8.39 | *W* = 43.00, *p* < 0.001 *** |
| **Reduced Morningness-Eveningness Questionnaire (r-MEQ) Score** | 15.29 ± 2.87 | 12.88 ± 3.59 | *W* = 814.00, *p* = 0.008 ** |
| **Reduced Morningness-Eveningness Questionnaire (r-MEQ) Type** |  |  |  |
| Morningness Type (score > 17) | 8 (11.59%) | 3 (4.35%) | $\chi^{2}$(2) = 8.24, *p* = 0.016 * |
| Eveningness Type (score < 12) | 3 (4.35%) | 12 (17.39%) |  |
| Neither Type (12 ≤ score ≤17) | 24(34.78%) | 19 (27.54%) |  |

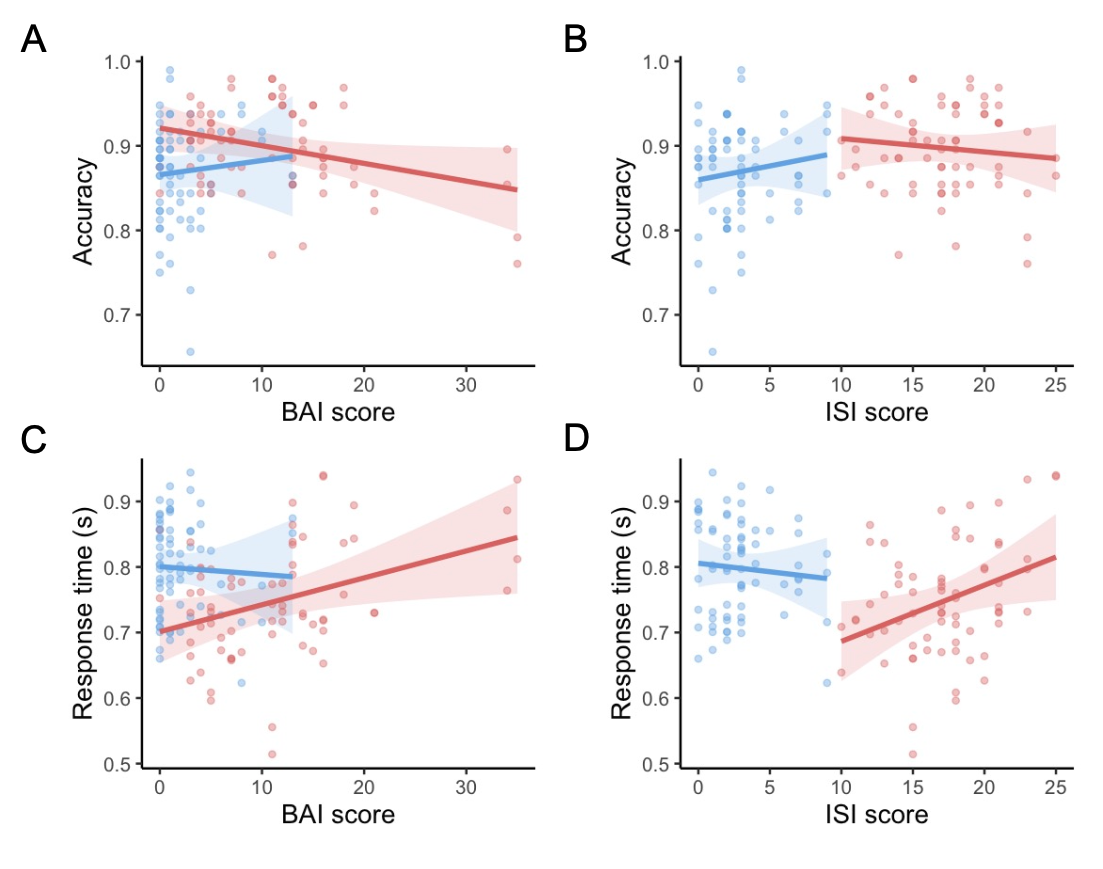

**Figure S1**. **Association between clinical and sleep-related measures and behavioral performance.** Model fitted associations between accuracy and (A) BAI score, (B) ISI score. Model fitted associations between response time and (C) BAI score and (D) ISI score.

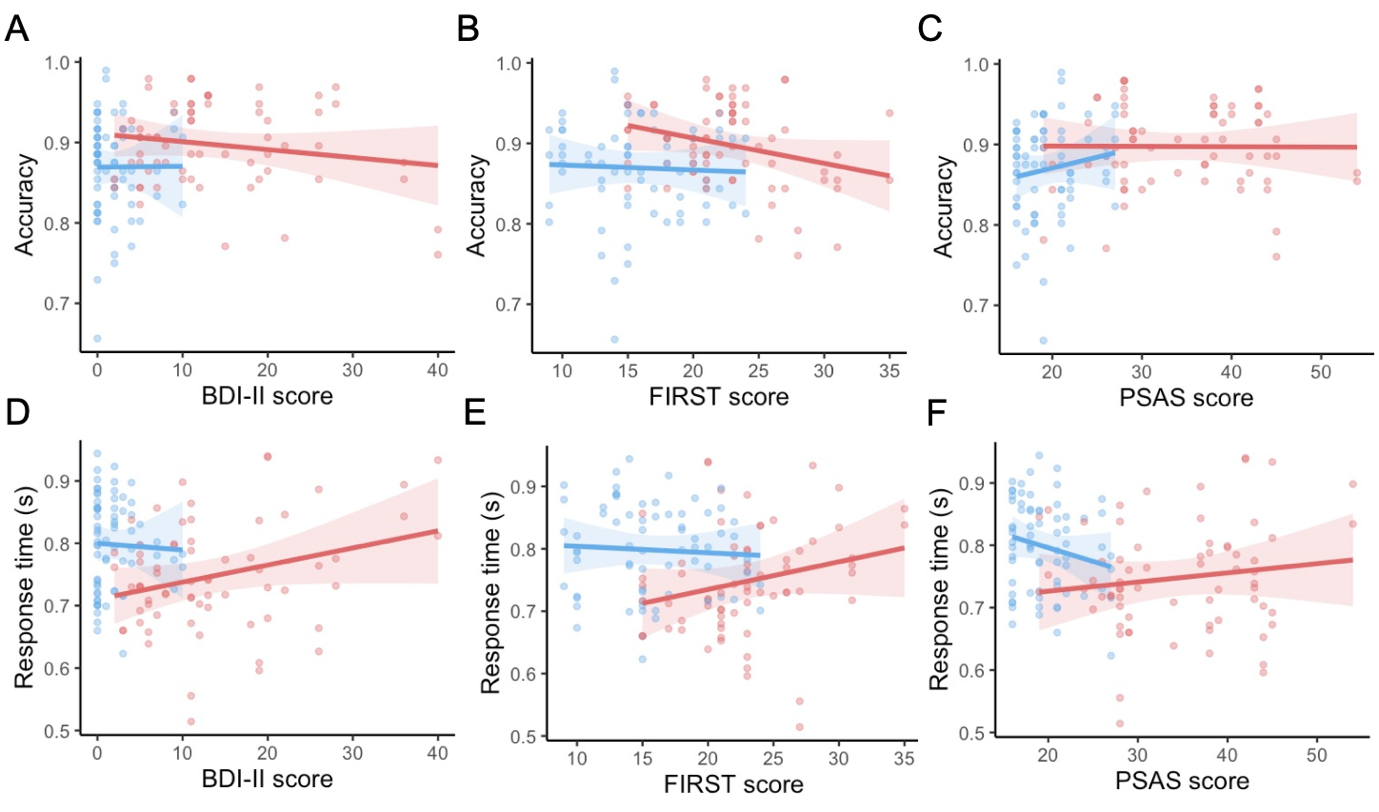

**Figure S2**. **Association between clinical and sleep-related measures and behavioral performance.** Model fitted associations between accuracy and (A) BDI-II score, (B) FIRST score and (C) PSAS score. Model fitted associations between response time and (D) BDI-II score, (E) FIRST score and (F) PSAS score.

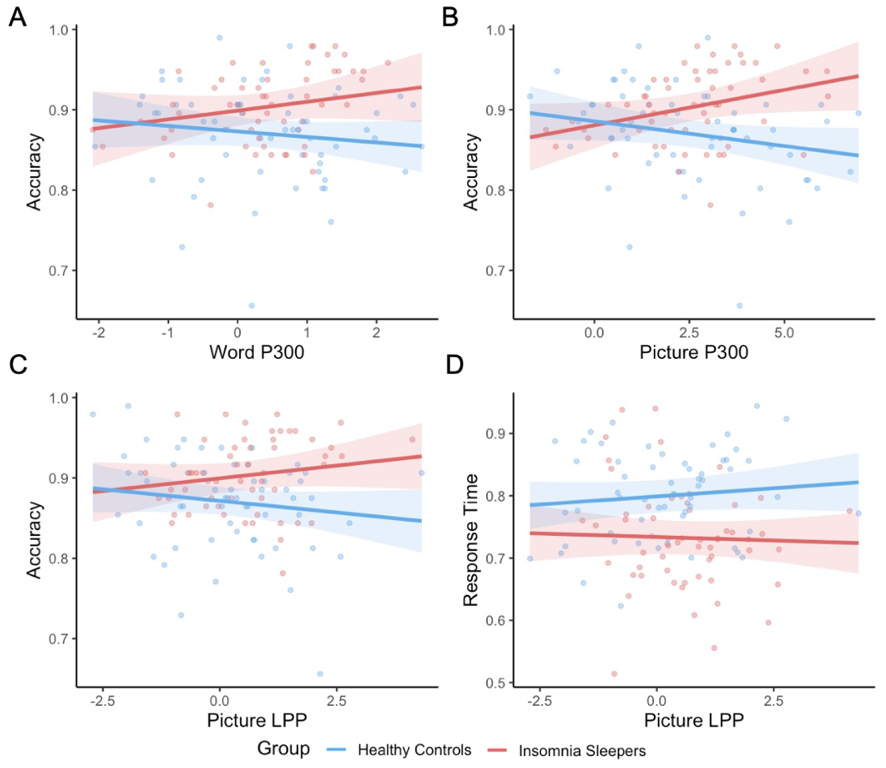

**Figure S3:** Model fitted associations between Accuracy and (A) word P300, (B) picture P300 and (C) picture LPP; Model fitted associations between Response Time and (D) picture LPP.

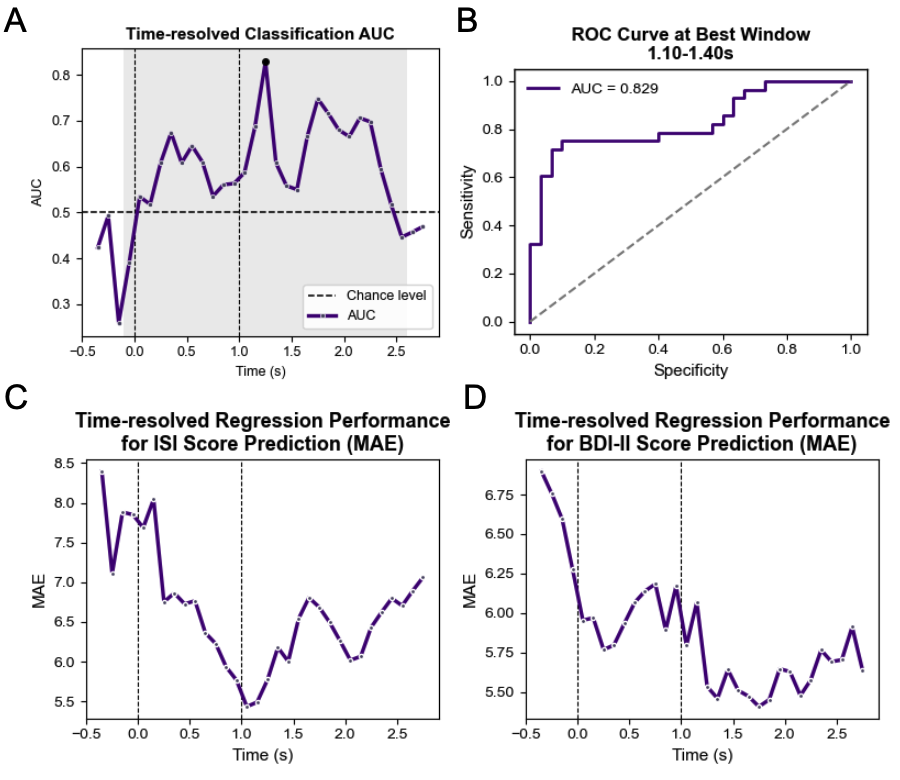

**Figure S4:** (A) AUC curve, (B) ROC curve at highest AUC window, (C) Time-resolved regression performance for ISI score prediction (MAE), (D) Time resolved regression performance for BDI-II score prediction (MAE).

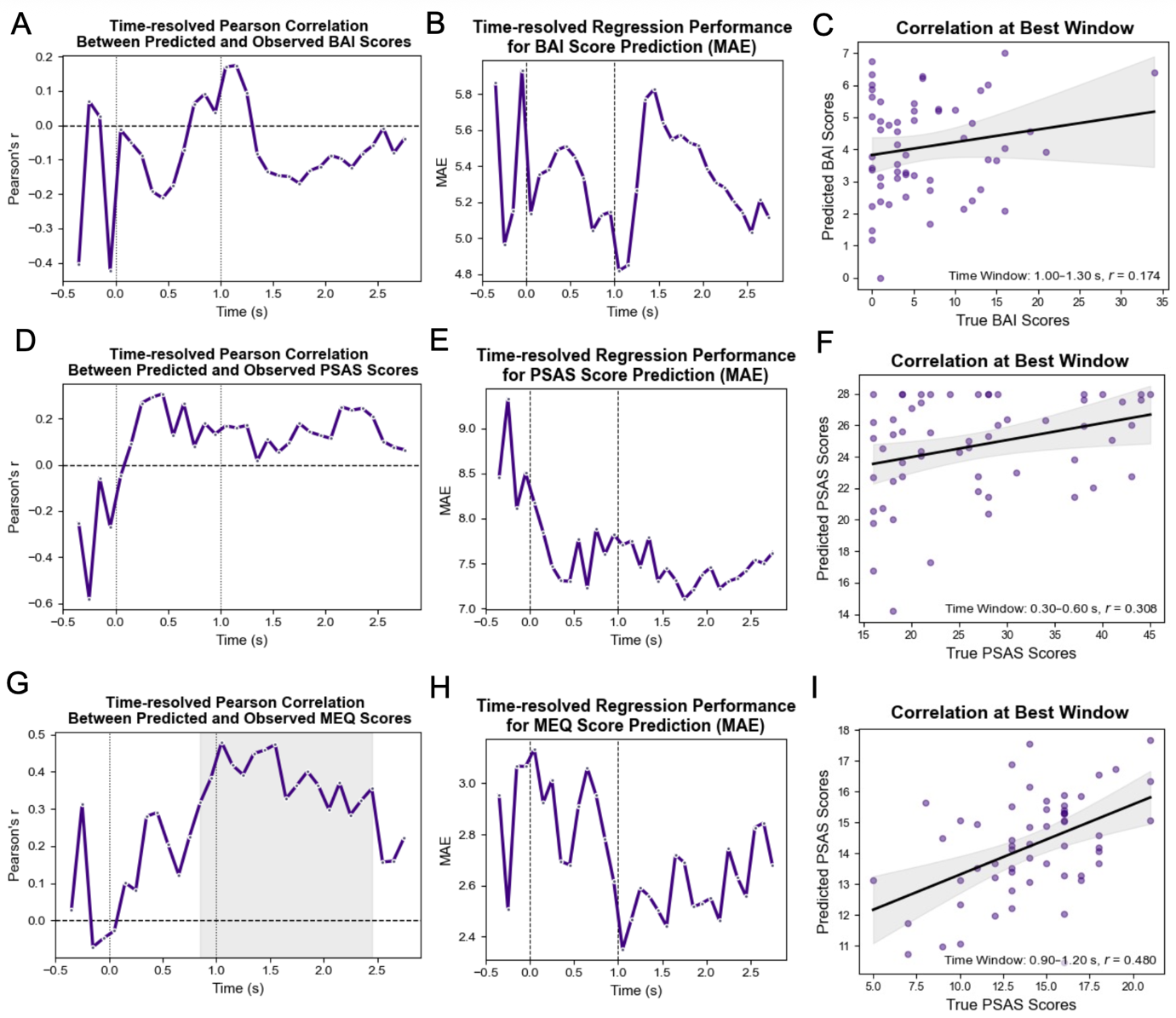

**Figure S5:** (A) Time-resolved Pearson Correlation between predicted and observed BAI scores. (B) Time-resolved regression performance for BAI score prediction (MAE). (C) Correlation between predicted and observed BAI scores at best window. (D) Time-resolved Pearson Correlation between predicted and observed PSAS scores. (E) Time-resolved regression performance for PSAS score prediction (MAE). (F) Correlation between predicted and observed PSAS scores at best window. (G) Time-resolved Pearson Correlation between predicted and observed MEQ scores. (H) Time-resolved regression performance for MEQ score prediction (MAE). (I) Correlation between predicted and observed MEQ scores at best window.

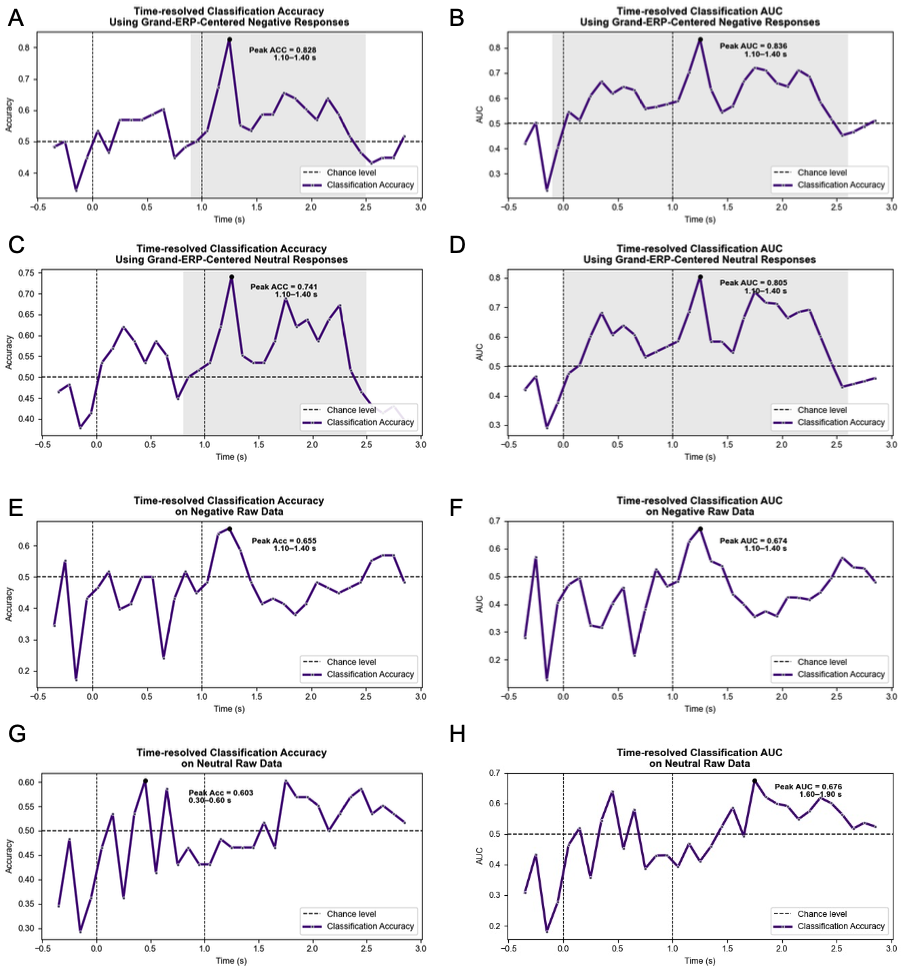

**Figure S6:** (A) Time-resolved classification accuracy using grand-ERP-centered negative responses. (B) Time-resolved classification AUC using grand-ERP-centered negative responses. (C) Time-resolved classification accuracy using grand-ERP-centered neutral responses. (D) Time-resolved classification AUC using grand-ERP-centered neutral responses. (E) Time-resolved classification accuracy on negative raw data. (F) Time-resolved classification AUC on negative raw data. (G) Time-resolved classification accuracy on neutral raw data. (H) Time-resolved classification AUC on neutral raw data

**Table S2:** Sensitivity analysis of association between behavior and group * emotion

| **Fixed effect** | **Full sample** | | **Sensitivity analysis** | |
| --- | --- | --- | --- | --- |
|  | **Test statistic** | ***p*** | **Test statistic** | ***p*** |
| **Accuracy** | | | | |
| Intercept | 30.942 | < .001 | 31.625 | < .001 |
| Group | 2.277 | .023 | 2.595 | .009 |
| Emotion | −2.704 | .007 | −2.681 | .007 |
| Group × Emotion | 0.249 | .803 | 0.237 | .812 |
| **Response time** | | | | |
| Intercept | 73.342 | < .001 | 73.499 | < .001 |
| Group | −2.918 | .005 | −3.162 | .002 |
| Emotion | 3.367 | .002 | 3.281 | .002 |
| Group × Emotion | 0.219 | .827 | 0.011 | .991 |

**Table S3:** Sensitivity analysis of association between behavior and MEQ

| **Fixed effect** | **Full sample** | | **Sensitivity analysis** | |
| --- | --- | --- | --- | --- |
|  | **Test statistic** | ***p*** | **Test statistic** | ***p*** |
| **Accuracy** | | | | |
| Intercept | 21.508 | < .001 | 22.451 | < .001 |
| MEQ | -2.794 | .007 | -2.917 | .005 |
| GroupID | -1.503 | .138 | -2.003 | .049 |
| EmotionNeutral | 4.121 | < .001 | 4.033 | < .001 |
| MEQ:GroupID | 1.884 | .064 | 2.514 | .014 |
| **Response time** | | | | |
| Intercept | 9.804 | < .001 | 9.966 | < .001 |
| MEQ | 2.213 | .030 | 2.252 | .028 |
| GroupID | 1.094 | .278 | 1.413 | .163 |
| EmotionNeutral | -9.623 | < .001 | -9.522 | < .001 |
| MEQ:GroupID | -1.617 | .111 | -2.016 | .048 |

**Table S4:** Sensitivity analysis of association between behavior and questionnaire scores in ID group

| **Fixed effect** | **Full sample** | | | **Sensitivity analysis** | |
| --- | --- | --- | --- | --- | --- |
|  | **Test statistic** | ***p*** | ***p_FDR*** | **Test statistic** | ***p*** |
| **Accuracy** | | | | | |
| BAI | -2.13 | .041 | .180 | -0.847 | .403 |
| BDII | -1.13 | .267 | .445 | 0.219 | .828 |
| FIRST | -1.86 | .072 | .180 | -1.490 | .147 |
| ISI | -0.687 | .497 | .621 | 0.060 | .952 |
| PSAS | -0.043 | .966 | .966 | 0.699 | .554 |
| **Response time** | | | | | |
| BAI | 2.430 | .021 | .073 | 1.820 | .078 |
| BDII | 1.850 | .074 | .123 | 1.210 | .237 |
| FIRST | 1.470 | .150 | .188 | 1.210 | .235 |
| ISI | 2.290 | .029 | .073 | 1.910 | .066 |
| PSAS | 0.854 | .400 | .400 | 0.536 | .596 |

**Table S5:** Sensitivity analysis of association between behavior and questionnaire scores in HC group

| **Fixed effect** | **Full sample** | | | **Sensitivity analysis** | |
| --- | --- | --- | --- | --- | --- |
|  | **Test statistic** | ***p*** | ***p_FDR*** | **Test statistic** | ***p*** |
| **Accuracy** | | | | | |
| BAI | 0.539 | .594 | .977 | 0.539 | .594 |
| BDII | 0.029 | .977 | .977 | 0.029 | .977 |
| FIRST | -0.273 | .787 | .977 | -0.273 | .787 |
| ISI | 0.859 | .397 | .977 | 0.859 | .397 |
| PSAS | 0.960 | .344 | .977 | 0.960 | .344 |
| **Response time** | | | | | |
| BAI | -0.311 | .758 | .813 | -0.311 | .758 |
| BDII | -0.239 | .813 | .813 | -0.239 | .813 |
| FIRST | -0.375 | .710 | .813 | -0.375 | .710 |
| ISI | -0.550 | .586 | .813 | -0.550 | .586 |
| PSAS | -1.290 | .205 | .813 | -1.290 | .205 |
